# Probabilistic sequence learning is expressed differently across neurocognitive processing stages in adolescents and adults

**DOI:** 10.64898/2026.12.16.774564

**Authors:** Eszter Tóth-Fáber, Andrea Kóbor, Ádám Takács, Lina Schubert, Foroogh Ghorbani, Dezső Németh, Alexander Münchau, Christian Beste

## Abstract

Probabilistic sequence learning (PSL) enables individuals to acquire regularities in their environment and adapt their behavior accordingly. Although behavioral learning appears to reach mature levels by adolescence, whether learned regularities are processed similarly at the neural level in adolescents and adults remains unclear. We investigated the behavioral and electrophysiological expression of PSL in 25 adolescents and 27 young adults performing a visuomotor sequence-learning task. Event-related brain potentials (ERPs) to sequence-defined pattern events and probabilistically predictable random events were examined across task progression. Both groups showed robust and comparable behavioral learning. In contrast, the ERP responses to the two event types varied across age groups and processing stages. Adolescents showed differences between event types in both the P1 and N170 ranges, whereas adults showed a reliable effect only in the N170 range. This N170 effect was significantly larger in adolescents than in adults. At later processing stages, P3-peak amplitudes differed between event types in adolescents but not in adults. Moreover, a late-P3 effect emerged progressively across the task in adolescents, whereas no corresponding effect was observed in adults. The early ERP effects may reflect the interplay of sequence knowledge, perceptual cueing, and task-related attention. Together, these findings indicate that comparable behavioral learning can be accompanied by distinct patterns of neural processing across adolescence and adulthood, with age-related differences in the timing and persistence of neural sensitivity to sequence-related information.

**Highlights:**

- Adolescents and adults showed comparable behavioral sequence learning.
- ERP responses to learned regularities differed across processing stages.
- N170 effects were present in both groups but were larger in adolescents.
- Late-P3 effects emerged across the task in adolescents but not in adults.
- Similar behavioral learning can conceal age-related differences in neural processing.

## 1. Introduction

Everyday environments contain sequential regularities in which preceding events constrain the likelihood of what will occur next. These regularities occur across different domains, from familiar action sequences to recurring patterns in language and perception. Through probabilistic sequence learning (PSL), individuals become sensitive to these regularities and adjust ongoing behavior accordingly (Aslin & Saffran, 2025; Conway, 2020; Frost et al., 2026). Sensitivity to sequential regularities can influence multiple stages of information processing, from relatively early perceptual encoding to later evaluative processes (Batterink et al., 2019; Daltrozzo & Conway, 2014; Takács et al., 2021; Tirou et al., 2026), thereby contributing to the acquisition of perceptual, motor, cognitive, and social skills (e.g., Ashby et al., 2010; Ullman, 2004). At the behavioral level, PSL appears to reach mature levels by early adolescence (Forest et al., 2023; Janacsek et al., 2012; Nemeth et al., 2013). Comparable behavioral learning, however, does not necessarily imply that sequential regularities influence information processing in the same way across development, because behavioral performance provides only an endpoint of processes unfolding over time (Batterink et al., 2019; Batterink & Paller, 2017). Furthermore, adolescence has long been regarded as a period of substantial reorganization of cortical circuitry, with developmental changes continuing into the early thirties (Konrad et al., 2013). Thus, adolescents and young adults may show similar behavioral sensitivity to sequential regularities while differing in the temporal organization of the corresponding neural responses. The present study investigated this possibility using event-related brain potentials (ERPs), which provide the temporal resolution needed to trace the expression of PSL across successive stages of processing during the adolescent-to-young-adult period.

This prolonged period of brain development is characterized by continuing structural and functional reorganization. Large-scale lifespan neuroimaging has shown that brain maturation follows nonlinear and regionally differentiated trajectories extending well beyond childhood and, for several structural features, into young adulthood (Bethlehem et al., 2022). Longitudinal work further indicates that different cortical systems follow distinct developmental trajectories rather than converging uniformly toward an adult state (Dorfschmidt et al., 2024). Furthermore, electrophysiological findings provide a complementary perspective. Large-scale resting-state EEG data suggest that several neural features follow nonlinear trajectories that stabilize only in early adulthood (Kasab et al., 2026). Longitudinal EEG evidence also indicates continuing reorganization of task-related neural dynamics across adolescence, including increasing temporal stability of task-evoked activity even when behavioral performance is already relatively mature (Liuzzi et al., 2023). Together, these findings suggest that developmental differences may be expressed not only behaviorally but also in the temporal dynamics of neural processing. Applied to PSL, adolescents and young adults may therefore show similar behavioral sensitivity to sequential regularities while differing in the timing or duration of the corresponding ERP effects.

The ERP components examined here continue to change across adolescence and young adulthood. Developmental studies of visual P1 and N170 responses, particularly in face-processing paradigms, indicate ongoing maturation across adolescence. P1 amplitude decreases substantially with age, accompanied by a comparatively small reduction in latency, whereas N170 amplitude increases more modestly but its latency decreases markedly across late childhood and adolescence (Itier & Taylor, 2004; Kuefner et al., 2010; Segalowitz et al., 2010). Later evaluative activity in the P3 range likewise remains developmentally dynamic. P3 latency generally decreases through adolescence, whereas developmental changes in amplitude and scalp distribution are more variable and depend on task characteristics (Riggins & Scott, 2020; van Dinteren et al., 2014b, 2014a). Moreover, the relative frontal contribution to the P3 appears to increase with age, indicating changes in the spatial organization of the component even when conventional parietal P3 amplitude is broadly comparable across adolescents and young adults (Mathes et al., 2016; Thillay et al., 2015; van Dinteren et al., 2014b). Time-frequency analyses in participants aged 13–24 years further suggest increasing temporal precision and event-related organization of the neural activity contributing to the P3 during this developmental period (Mathes et al., 2016). These age-related differences make it important to distinguish general developmental differences in ERP morphology from developmental differences in the modulation of these components by PSL.

A key question, therefore, is whether learned regularities systematically modulate these ERP components. Recent evidence for effects on early visual processing is mixed. In serial reaction time (SRT) paradigms, sequence learning has been associated with reduced P1 amplitudes, consistent with reduced demands in early perceptual or attentional processing as regularities are acquired (Lum et al., 2019). However, subsequent work using a more controlled SRT design failed to replicate reliable P1, N1, or P3 modulation despite clear behavioral learning (Fujii et al., 2022). Experimentally learned visual and orthographic distributional regularities provide further evidence that acquired regularity information can influence early occipitotemporal processing, with effects observed across the P1–N170 range in both children and adults (S. X. Tong et al., 2023; X. Tong et al., 2020a, 2020b). In some of these studies, regularity effects extended into later processing stages as well. Thus, the neural expression of learned regularities is not confined to a single processing stage and appears to depend on the type of regularity and the demands of the task. Developmental studies further suggest that such regularity-sensitive neural responses can already be robust before adulthood: children and adolescents have shown learning- or predictability-related modulation of P3 activity, together with behavioral benefits from predictive context (Jost et al., 2015; Thillay et al., 2015). Collectively, these findings suggest that sensitivity to learned sequential regularities can be expressed at both early and later stages of processing, while leaving open whether their temporal distribution changes from adolescence to adulthood.

More directly relevant to the present study, adult ERP research using the Alternating Serial Reaction Time (ASRT) task indicates that sensitivity to sequential structure is expressed across multiple stages of processing. In the cued version of the ASRT task, pattern and random events alternate, with pattern events following a repeating sequence and intervening events selected randomly from the possible stimulus directions (Kóbor et al., 2018; Nemeth et al., 2013; Song et al., 2007; Tóth-Fáber, Janacsek, Szőllősi, et al., 2021; see also Figure 1 and the Methods section). The two event types are visually distinguished, and participants are instructed to search for the repeating order among the pattern events. This alternating structure also creates probabilistic regularities across runs of three consecutive trials (triplets), such that some triplets occur more frequently than others. In this task, event types differing in their sequential and probabilistic properties elicited distinct early and later ERP responses, and the magnitude of the early P1 effects did not increase or decrease systematically with objective event probability (Kóbor et al., 2018). This suggests that early responses may also reflect task-related factors, including sequential context, expectancy, and attentional demands.

**Figure 1.**
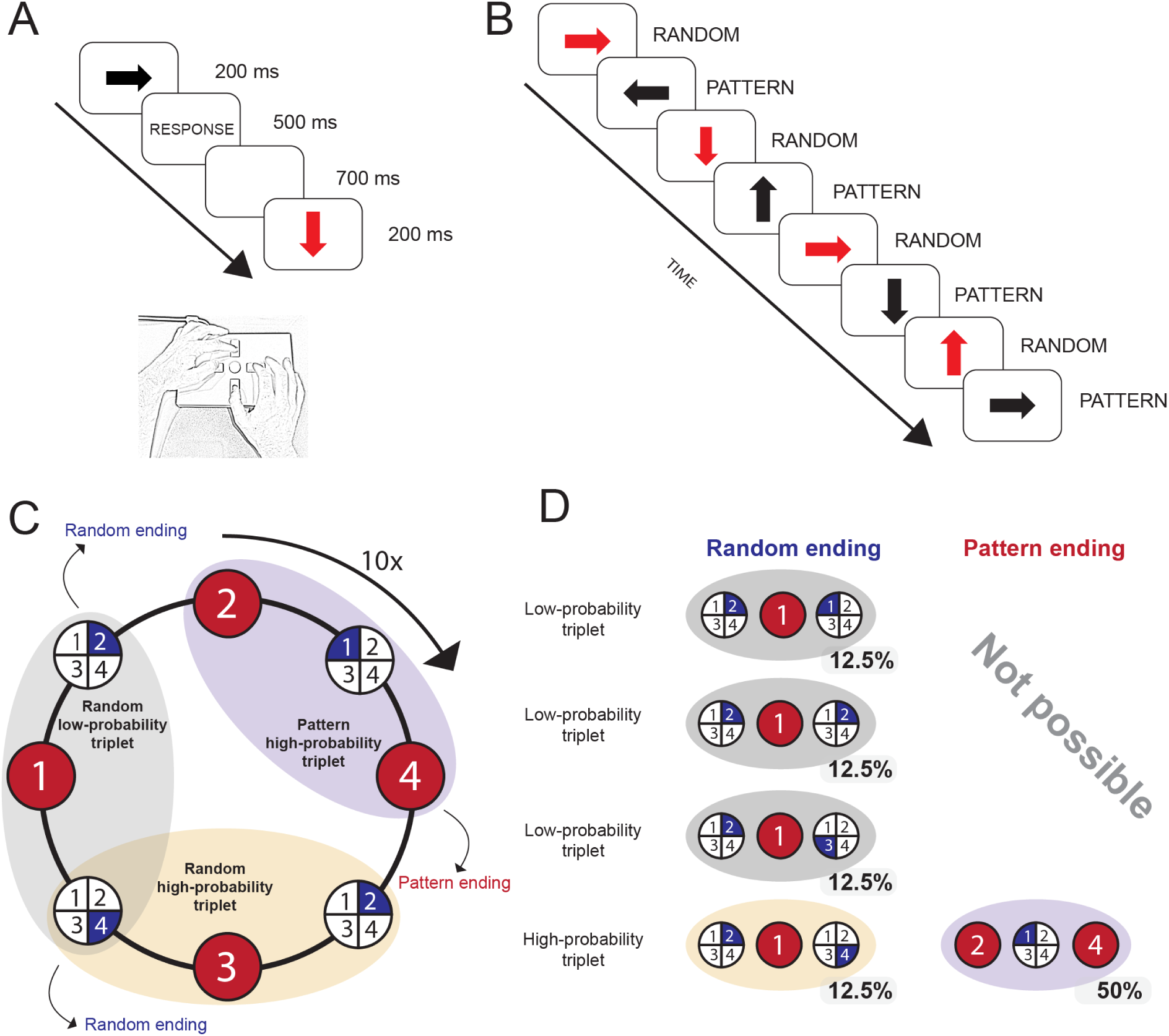
The cued Alternating Serial Reaction Time (ASRT) task. **A)** Schematic representation of the ASRT task. Participants responded to the direction of centrally presented arrows using a response pad. Pattern elements were presented in black and random elements in red. **B)** Example of the alternating sequence structure (1-r-2-r-3-r-4-r), with numbers indicating the four spatial directions and *r* indicating a randomly selected direction. **C)** Three successive trials formed a triplet. Purple shading indicates high-probability pattern trials, gold shading indicates high-probability random trials, and grey shading indicates low-probability random trials. Only high-probability pattern and high-probability random trials were included in the analyses. **D)** The alternating sequence structure resulted in 16 high-probability and 48 low-probability triplets among the 64 possible triplets. High-probability triplets accounted for 62.5% and low-probability triplets for 37.5% of all trials. PSL was quantified as the difference in accuracy or reaction times between high-probability pattern and high-probability random trials, which have identical probabilistic properties but differ in whether the final element belongs to the predetermined sequence or is randomly selected.

Later activity in the P3 range was also sensitive to PSL. Across cued and uncued (i.e., without visual distinction) versions of the ASRT task, different phases of the broader P3 response were sensitive to different aspects of sequential structure (Kóbor et al., 2018, 2019). Specifically, the P3 peak differentiated sequence and random events, whereas late P3 activity reflected probabilistic relations among random events (Kóbor et al., 2019). Decomposition and multivariate analyses further suggest that sequential and probabilistic information in the cued ASRT task is represented by partly distinguishable and temporally overlapping neural processes, with probabilistic information emerging earlier than the sequence-related distinction between pattern and random events matched in objective probability (Takacs et al., 2024; Takács et al., 2021). Together, these findings indicate that PSL in adults is expressed across a succession of early and later processing stages rather than in a single ERP component. Whether this temporal profile is already present in adolescence remains unclear.

To our knowledge, no previous study has directly compared the temporal expression of PSL between adolescents and young adults performing the cued ASRT task. The present study addressed this question by comparing the behavioral and ERP manifestations of PSL in participants aged 13–29 years and by examining how these effects changed over the course of the task. Although adolescence and adulthood are separated by socially and legally defined boundaries, reaching adulthood does not mark the end of brain development. Since neural maturation continues across late adolescence and young adulthood, this age range is particularly informative for examining developmental differences in how PSL is reflected in neural activity (cf. Mathes et al., 2016; Thillay et al., 2015).

In the present study, PSL was operationalized by comparing high-probability pattern and high-probability random events. Critically, both are the final elements of high-probability triplets, while differing in whether the current event is determined by the repeating sequence (Figure 1). This contrast therefore indexes differential processing of deterministic sequence events and probabilistically predictable random events within the same learned sequential environment. Behavioral analyses assessed whether this effect was present in both age groups and changed across task progression, whereas ERP analyses traced its expression across the P1, N170, P3, and late P3 time ranges.

Based on previous behavioral research, both adolescents and young adults were expected to demonstrate significant PSL. At the neural level, prior adult findings with the ASRT task led us to expect PSL-related modulation in more than one ERP time range. However, we did not formulate directional amplitude predictions because learned regularities can be associated with either enhancement or attenuation of neural responses depending on the processing stage and task context (De Lange et al., 2018; Summerfield & De Lange, 2014). Within the broader P3 interval, we expected the P3 peak to show greater sensitivity to PSL than the late P3, consistent with previous findings (Kóbor et al., 2018, 2019). The developmental question was whether adolescents and young adults would show the same temporal distribution of PSL-related ERP effects or whether these effects would emerge at different stages of processing. Thus, developmental differences in the timing or duration of ERP modulation could reveal differences in the temporal expression of PSL even in the presence of comparable behavioral learning.

## 2. Methods and materials

### 2.1. Participants

55 participants took part in our study, 28 adults aged between 19 and 29 years and 27 adolescents aged between 13 and 18 years. Three participants were excluded: one participant from the adult group due to technical error and one participant from each group due to excessive EEG artifacts (see the details in the EEG analysis section). Hence, the final sample consisted of 27 adults (8 men, 19 women, *M_age_* = 23.11 years, *SD_age_* = 2.97 years) and 25 adolescents (14 boys, 11 girls, *M_age_* = 14.76 years, *SD_age_* = 1.39 years). Based on self- and parent-reports, none of the participants had any neurological, psychiatric or neurodevelopmental disorder or took centrally acting medication. All participants had normal or corrected-to-normal vision and hearing.

Participants were recruited from the volunteer pool of the Technische Universität Dresden and the University Clinic Carl Gustav Carus (25 adolescents and 4 adults), the University of Lübeck (9 adults) in Germany, and the Eötvös Loránd University in Hungary (14 adults). The experimental procedure, the EEG protocol as well as the EEG equipment were identical across all measuring sites. Written informed consent was obtained from all adult participants and caregivers of all underage participants, and underage participants provided informed verbal consent before enrollment. The study was approved by the ethics committee of the universities and was performed in accordance with the Declaration of Helsinki.

### 2.2. The cued Alternating Serial Reaction Time task

PSL was measured with the cued version of the Alternating Serial Reaction Time (ASRT) task (Nemeth et al., 2013), which was adapted to EEG/ERP measurements (Kóbor et al., 2018). In this task, an arrow appeared at the center of the screen and participants were instructed to press the corresponding key to the direction of the arrow on the Cedrus RB-540 response pad as quickly and accurately as possible (Fig. 1).

The stimulus presentation followed an eight-element sequence, where pattern and random elements alternated with each other (e.g., 1-r-2-r-3-r-4-r, where numbers indicated the four spatial directions [1 = left, 2 = up, 3 = down, 4 = right] and ‘r’ indicated a randomly selected direction out of the four possibilities). Pattern elements were presented in black and random elements were red. Participants were informed of the alternating sequence and were instructed to find the pattern of the black arrows’ directions. Explicit sequence knowledge was probed after each block by asking participants to reproduce the pattern sequence. These reports were not included in the present analyses, and no additional assessment of explicit sequence knowledge was conducted after task completion.

In the task, three successive trials were referred to as triplets. Due to the alternating sequence, some triplets are more probable than others. The alternating sequence structure generates 64 unique triplets, comprising all pattern-random-pattern (50%) and random-pattern-random (50%) combinations. Of these, 16 are high-probability triplets and 48 are low-probability triplets. Given the example sequence, 1-r-2-r-3-r-4-r, 1-X-2, 2-X-3, 3-X-4 and 4-X-1 (where X is the middle element of the triplet) occurred with a higher probability as their last element could be either a pattern or a random element. Consequently, high-probability triplets accounted for 62.5% of all trials: they could occur either as pattern-random-pattern triplets (50%) or by chance in 25% of random-pattern-random triplets (12.5%). In contrast, low-probability triplets could occur only in the random-pattern-random structure. Their first two trials can each take any of the four possible stimulus positions, whereas the third trial has only three possible positions because the remaining position would form a high-probability triplet. As a result, low-probability triplets comprise the remaining 37.5% of all trials.

Based on triplet probability and sequence structure, three trial types were distinguished: (1) high-probability pattern trials, which were the final elements of high-probability triplets and belonged to the predetermined sequence; (2) high-probability random trials, which were random final elements of high-probability triplets; and (3) low-probability random trials, which were random final elements of low-probability triplets.

The task consisted of 20 blocks of 85 trials, each block lasting around 1.5 minutes. Self-paced breaks were provided between the blocks. The first five trials of each block were practice random trials, then the eight-element sequence was repeated ten times. Each stimulus was presented at the center of the screen for 200 ms, followed by a blank screen that remained until the participant responded or for a maximum of 500 ms. After the response window, a fixed 700-ms blank interval preceded the presentation of the next stimulus. In case of an incorrect response, 500 ms after incorrect response onset, a black “X” was presented for another 500 ms, whereas omitted responses (i.e., no response within the 500-ms response window) were followed by a 500-ms presentation of an exclamation mark (“!”). The task was implemented using Presentation software (v. 23.0; Neurobehavioral Systems Inc., Berkeley, CA).

To quantify PSL, we focused only on high-probability triplets. This way, the statistical properties of the to-be-compared pattern and random trials (i.e., whether they are high- or low-probability triplets) are identical as they are both the last elements of a high-probability triplet, while their sequence properties differ as one is a part of the predetermined sequence and the other is a random element. PSL is quantified as the difference in accuracy or RTs between pattern and high-probability random trials.

### 2.3. Behavioral data analysis

Accuracy scores and RTs were calculated separately for pattern and high-probability random trials. Trials with omitted responses were excluded from all analyses, and RT analyses included only correct responses. Trills (e.g., 1-2-1) and repetitions (e.g., 2-2-2) were excluded because of pre-existing response tendencies (Howard et al., 2004). The first seven trials of each block, that is, the five random practice trials and the first two trials of the alternating sequence, technically not forming a triplet, were also excluded. The remaining trials were categorized using a moving-window approach: each trial successively served as the third (predicted), second (interim) and first (predictor) element of three overlapping triplets. Importantly, performance was not quantified at the triplet level. Instead, accuracy scores and RTs were calculated for the final trial of each triplet.

For statistical analysis, blocks were collapsed into four consecutive 5-block bins. For each participant and each 5-block bin, mean accuracy and median RT were calculated separately for pattern and high-probability random trials. PSL is defined by the difference in accuracy or RTs between pattern and high-probability random trials. A greater difference indicates better learning. Behavioral data was analyzed in RStudio (v. 2025.05.0). Mixed ANOVAs were conducted on accuracy and RT data. The Greenhouse-Geisser epsilon (ε) correction was used when necessary. Original *df* values and corrected *p* values (if applicable) are reported with partial eta-squared (*η*^2^*_p_*) as a measure of effect size. Post-hoc pairwise comparisons were performed using Tukey-adjusted tests.

### 2.4. Procedure and EEG recording and pre-processing

The entire experimental procedure lasted about 2.5 hours, including the application and removal of the electrode cap. For EEG recording, 60 Ag/AgCl electrodes (EasyCap, Germany), BrainAmp Standard amplifier and Brain Vision Recorder 1.2 software (Brain Products GmbH, Gilching, Germany) were employed. The electrode layout was based on the standard 10%-system with equidistant scalp positions. The ground electrode was positioned at θ = 58, ϕ = 78, whereas the reference electrode was placed at θ = 90, ϕ = 90. Electrode impedances were kept below 10 kΩ. EEG signals were recorded at a sampling rate of 500 Hz, but were downsampled to 256 Hz during EEG preprocessing. EEG preprocessing was performed in Matlab 2019a (The MathWorks Corp., Natick, MA, USA) using Automagic (Pedroni et al., 2019) and EEGLAB (Delorme & Makeig, 2004). The PREP preprocessing pipeline (Bigdely-Shamlo et al., 2015) was applied to suppress 50-Hz line noise using a multi-taper approach and to compute a robust average reference while identifying and excluding contaminated channels. During this procedure, flat, noisy, and outlier channels were detected and removed. The continuous EEG data were band-pass filtered between 0.5 and 40 Hz (sinc FIR filter, order: 86) (Widmann et al., 2015). Electrooculographic (EOG) artefacts were corrected using a subtraction-based procedure (Parra et al., 2005). Residual ocular and muscle artefacts were subsequently identified and removed with the independent component analysis–based Multiple Artefact Rejection Algorithm (Winkler et al., 2011, 2014). Independent components reflecting cardiac activity were detected using ICLabel (Pion-Tonachini et al., 2019) and excluded from the data. Finally, all previously removed channels were reconstructed by spherical interpolation.

### 2.5. EEG analysis

The pre-processed data were segmented in Brain Vision Analyzer 2.2.2 (Brain Products GmbH), separately for pattern and high-probability random conditions. Segments started at - 200 ms and ended at 600 ms relative to stimulus onset. Only segments with correct responses were included. Following segmentation, we used an automatic artifact rejection algorithm implemented in Brain Vision Analyzer software. This algorithm rejected segments where the activity exceeded +/- 100 μV at any electrode site. Two participants were excluded due to excessive artifacts, as more than 30% of the segments were rejected in every block bin under both conditions. In the final sample, across block bins, the average of retained segments was 182.08 (range = 137-194) for pattern segments and 43.94 (range = 34-55) for high-probability random segments in the adult group and it was 178.73 (range = 151-194) for pattern segments and 42.58 (range = 34-52) for high-probability random segments in the adolescent group. The retained segments were then baseline-corrected based on the 200-ms interval before the stimulus onset. Finally, the segments were averaged for pattern and high-probability random trials in each of the four 5-block bins.

For each age group separately, grand-average ERP waveforms collapsed across triplet types and block bins were visually inspected to identify the components of interest and determine their characteristic latency ranges and scalp distributions. Electrode locations were selected based on a combination of previous literature and the scalp sites at which the respective components showed maximal amplitudes in the present data. For the early components, the first positive and first negative deflections were identified as the P1 and N170, respectively. Mean amplitudes were quantified within age-specific 40-ms time windows centered on the corresponding grand-average peaks (±20 ms). For the P1, these windows were 80–120 ms in adults (grand-average peak ≈ 98 ms) and 90–130 ms in adolescents (grand-average peak ≈ 113 ms). For the N170, the windows were 125–165 ms in adults (grand-average peak ≈ 145 ms) and 152–192 ms in adolescents (grand-average peak ≈ 172 ms). P1 amplitudes were averaged over left (O1, O9, P7, P9) and right (O2, O10, P8, P10) occipito-parietal electrode pools, whereas N170 amplitudes were averaged over more restricted left (P7, P9) and right (P8, P10) parietal pools. Accordingly, age-group comparisons of P1 and N170 amplitudes reflect differences in component amplitudes quantified within their respective age-specific latency windows rather than within identical post-stimulus intervals. The broader P3 response was divided into an earlier P3-peak interval and a later interval corresponding to the descending portion of the P3. P3-peak amplitudes were quantified between 250 and 380 ms, whereas late-P3 amplitudes were quantified between 380 and 600 ms, that is, across the remaining post-P3-peak portion of the analyzed epoch (cf. Kóbor et al., 2019, 2021). Both measures were averaged over central (CP1, CP2, Cz, CPz) and parietal (Pz, P1, P2, PO1, PO2) electrode pools, corresponding to the regions where the P3 showed maximal amplitudes in the present data. For all components, the resulting mean amplitudes were submitted to mixed ANOVAs, conducted in RStudio (v. 2025.05.0). Statistical analyses followed the same procedures and corrections as described in the behavioral data analysis section.

## 3. Results

### 3.1. Behavioral results

A mixed ANOVA was conducted on accuracy scores and RTs separately with Age group (adolescents vs. adults) as between-subjects factor and Triplet type (pattern vs. high-probability random) and Block (Blocks 1-5, 6-10, 11-15 and 16-20) as within-subject factors.

Regarding accuracy scores, the ANOVA revealed a trend-level difference in baseline accuracy scores, that is, accuracy scores irrespective of trial types, differed between the age groups (near-significant main effect of Age group: *F*(1, 50) = 3.96, *p* = .052, *η^2^_p_* = .07). Post-hoc analysis showed that overall, adolescents were less accurate (*M* = 93.7%) than adults (*M* = 94.9%). Baseline accuracy scores changed throughout the task (significant main effect of Block: *F*(3, 150) = 3.16, *p* = .04, *η^2^_p_* = .06). Post-hoc analysis showed a higher baseline accuracy in Blocks 10-15 (*M* = 94.7%) than in Blocks 1-5 (*M* = 93.6%, p = .049), while other block bins did not differ from each other (all *p*s > .13). The sample showed significant PSL on the task (significant main effect of Triplet type: *F*(1, 50) = 21.06, *p* < .001, *η^2^_p_* = .30), with higher accuracy scores on pattern (*M* = 95.2%) than on high-probability random trials (*M* = 93.4%), but learning did not change throughout the task (non-significant Triplet type × Block interaction: *F*(3, 150) = 1.66, *p* = .18, *η^2^_p_* = .03). Importantly, we did not find any age effect either on baseline accuracy scores (non-significant Age group × Block interaction: *F*(3, 150) = 0.95, *p* = .40, *η^2^_p_* = .02) or on PSL (non-significant Age group × Triplet type interaction: *F*(1, 50) = 0.18, *p* = .68, *η^2^_p_* = .004 and non-significant Age group × Triplet type × Block interaction: *F*(3, 150) = 0.26, *p* = .83, *η^2^_p_* = .005, Fig. 2A).

**Figure 2.**
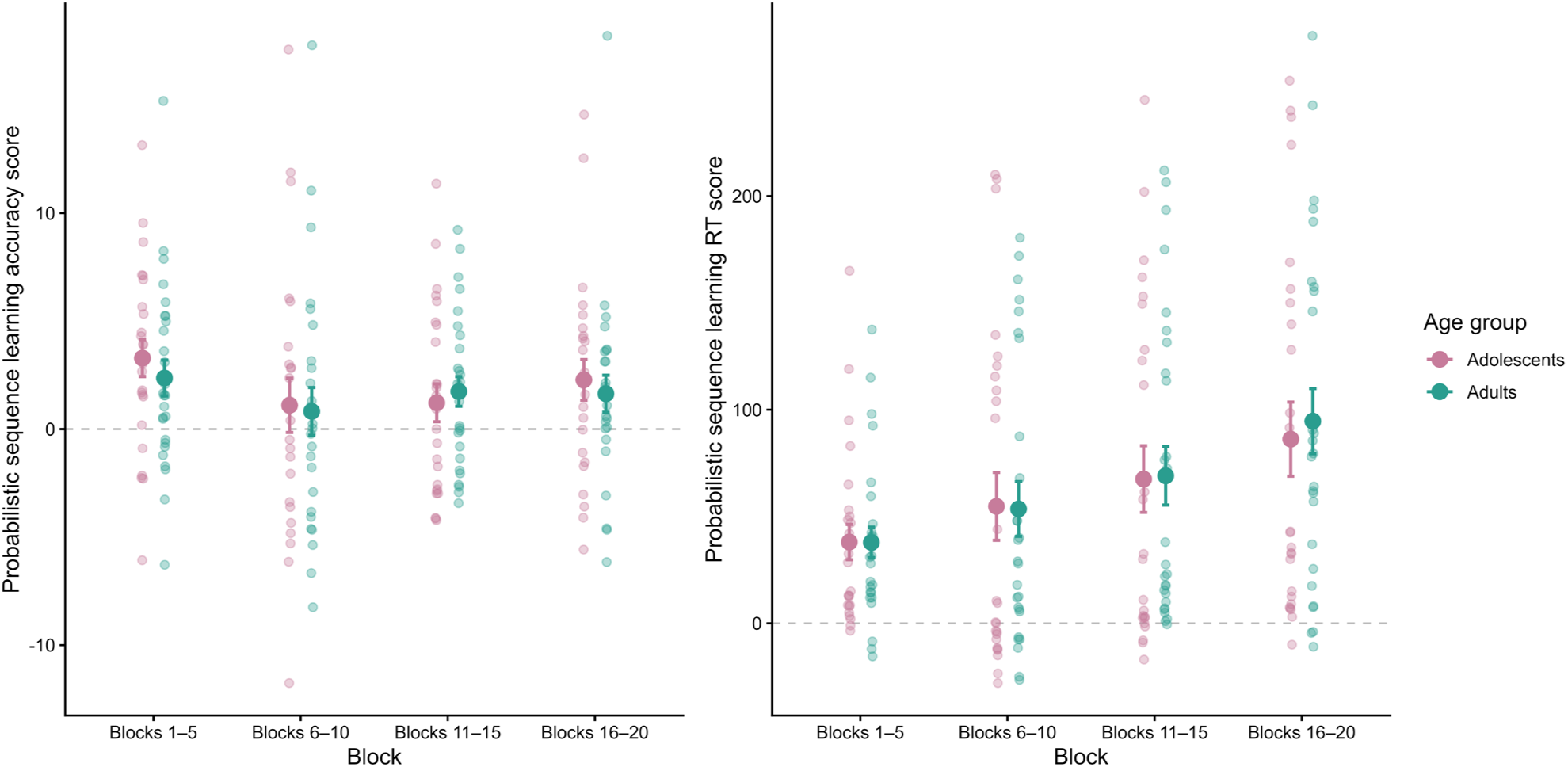
Learning performance in the cued ASRT task. The plots illustrate changes in (A) accuracy and (B) reaction time (RT) across task blocks, with performance displayed in five-block intervals. Adolescents are shown in pink and adults in green. Learning scores are calculated by comparing performance on pattern and high-probability random trials, with higher scores indicating better learning. Light-colored points represent individual participants’ performance, whereas dark-colored circles represent mean group performance at each block interval. Error bars indicate the standard error of the mean. The dashed horizontal line represents a learning score of zero.

Regarding RT scores, the ANOVA revealed a trend-level difference in baseline RTs (i.e., RTs irrespective of trial types) between the age groups (near-significant main effect of Age group: *F*(1, 50) = 3.94, *p* = .053, *η^2^_p_* = .07), showing that adolescents (*M* = 348 ms) were slower on the task than adults (*M* = 326 ms). Baseline RTs changed throughout the task (significant main effect of Block: *F*(3, 150) = 47.11, *p* < .001, *η^2^_p_* = .49), with slower RTs in Blocks 1-5 (*M* = 362 ms) than all the other block bins (*M_Blocks 6-10_* = 333 ms, *M_Blocks 11-15_* = 329 ms, *M_Blocks 16-20_* = 325 ms, all *p*s < .001). The remaining block bins did not differ from each other (all *p*s > .07). Significant PSL was also found in the task (significant main effect of Triplet type: *F*(1, 50) = 53.68, *p* < .001, *η^2^_p_* = .52), with faster RTs on pattern (*M* = 306 ms) than on high-probability random trials (*M* = 369 ms). Learning also changed throughout the task (significant Triplet type × Block interaction: *F*(3, 150) = 18.70, *p* < .001, *η^2^_p_* = .27). Post-hoc analysis showed that learning was already significant in Blocks 1-5 *(M_pattern_* = 343 ms vs. *M_random_* = 381, *p* < .001) and gradually increased over the task (in Blocks 16-20: *M_pattern_* = 280 ms vs. *M_random_* = 370 ms, *p* < .001). Importantly, similarly to the accuracy scores, no age-related effect was found either on RTs (non-significant Age group × Block interaction: *F*(3, 150) = 0.66, *p* = .53, *η^2^_p_* = .01) or on PSL (non-significant Age group × Triplet type interaction: *F*(1, 50) = 0.02, *p* = .90, *η^2^_p_* < .001 and non-significant Age group × Triplet type × Block interaction: *F*(3, 150) = 0.18, *p* = .82, *η^2^_p_* = .004, Fig. 2B).

A trend-level main effect of Age group was found in both accuracy and RT analysis. This suggests that adolescents and adults might show slightly different baseline performance on the task. To make sure that potential baseline performance differences between age groups do not mask learning differences, we conducted the same analysis as reported before on standardized scores. Standardization was conducted in the following way: we divided each participants’ raw accuracy and RT values of each trial type and each 5-block bin by their own average performance (i.e., baseline accuracy and RTs) in the first 5-block bin of the task (Nitsche et al., 2003; Tóth-Fáber, Janacsek, & Németh, 2021). This way, participants’ performance was compared to their baseline performance. Participants’ performance was around 1 at the beginning of the task and changed as the task progressed. Values above 1 meant that responses were less accurate or slower on a given trial compared to the first 5-block bin of the task. Meanwhile, values below 1 meant that responses were more accurate or faster than at the beginning of the task. Identical mixed ANOVAs were conducted on these ratio scores, separately for accuracy and RT ratio scores. Similarly to the original analyses, no age-related effect was found (for the exact statistics, see Supplementary Table S1).

### 3.2. ERP results

#### 3.2.1. P1 component

A mixed ANOVA with Age group (adults vs. adolescents) as a between-subjects factor and Triplet type (pattern vs. high-probability random trials), Block (Blocks 1-5, 6-10, 11-15 and 16-20), and Laterality (right vs. left) as within-subject factors was conducted on the mean amplitude of P1. The exact statistics are presented in Table 1. In the main text, we only report the significant results with post-hoc analyses.

**Table 1.** ANOVA results for P1 component.

| Main effects and interactions | *F* | *p* | *η<sup>2</sup><sub>p</sub>* |
|---|---|---|---|
| Age group | 12.01 | **.001** | .19 |
| Triplet type | 8.23 | **.006** | .14 |
| Block | 16.72 | **< .001** | .25 |
| Laterality | 6.67 | **.013** | .12 |
| Age group × Triplet type | 3.08 | *.085* | .06 |
| Age group × Block | 0.72 | .51 | .01 |
| Age group × Laterality | 1.04 | .31 | .02 |
| Triplet type × Block | 1.31 | .27 | .03 |
| Triplet type × Laterality | 9.18 | **.004** | .16 |
| Block × Laterality | 0.49 | .68 | .01 |
| Age group × Triplet type × Block | 1.48 | .23 | .03 |
| Age Group × Triplet type × Laterality | 0.34 | .56 | .01 |
| Age group × Block × Laterality | 0.73 | .54 | .01 |
| Triplet type × Block × Laterality | 1.74 | .16 | .03 |
| Age group × Triplet type × Block × Laterality | 0.03 | .99 | .001 |

*Notes.* Significant (*p* < .05) results are presented in **bold** while tendencies (*p* < .10) are presented in *italics*.

The ANOVA revealed a significant difference between adults and adolescents in the mean amplitude of P1, with a higher amplitude in adolescents (*M* = 4.71 µV) than adults (*M* = 2.30 µV). Mean amplitude was also higher for high-probability random trials (*M* = 3.70 µV) compared to pattern trials (*M* = 3.32 µV), and over the right electrodes (*M* = 3.94 µV) compared to the left ones (*M* = 3.07 µV). Mean amplitude increased with task progression, with the lowest amplitude in Blocks 1-5 (*M* = 3.12 µV). Follow-up comparisons revealed significantly higher amplitudes in all subsequent block bins compared with Blocks 1–5 (all *ps* < .001), while amplitudes did not differ between the remaining block bins (all *ps* > .23).

A trend-level Age group × Triplet type interaction was observed, indicating that the effect of triplet type differed between age groups. While pattern and high-probability random trials did not differ in adults (*M_pattern_* = 2.23 µV, *M_random_* = 2.38 µV, *p* = .43), adolescents showed higher amplitudes for high-probability random compared to pattern trials (*M_pattern_* = 4.41 µV, *M_random_* = 5.01 µV, *p* = .002, see Fig. 3A, B and C).

**Figure 3.**
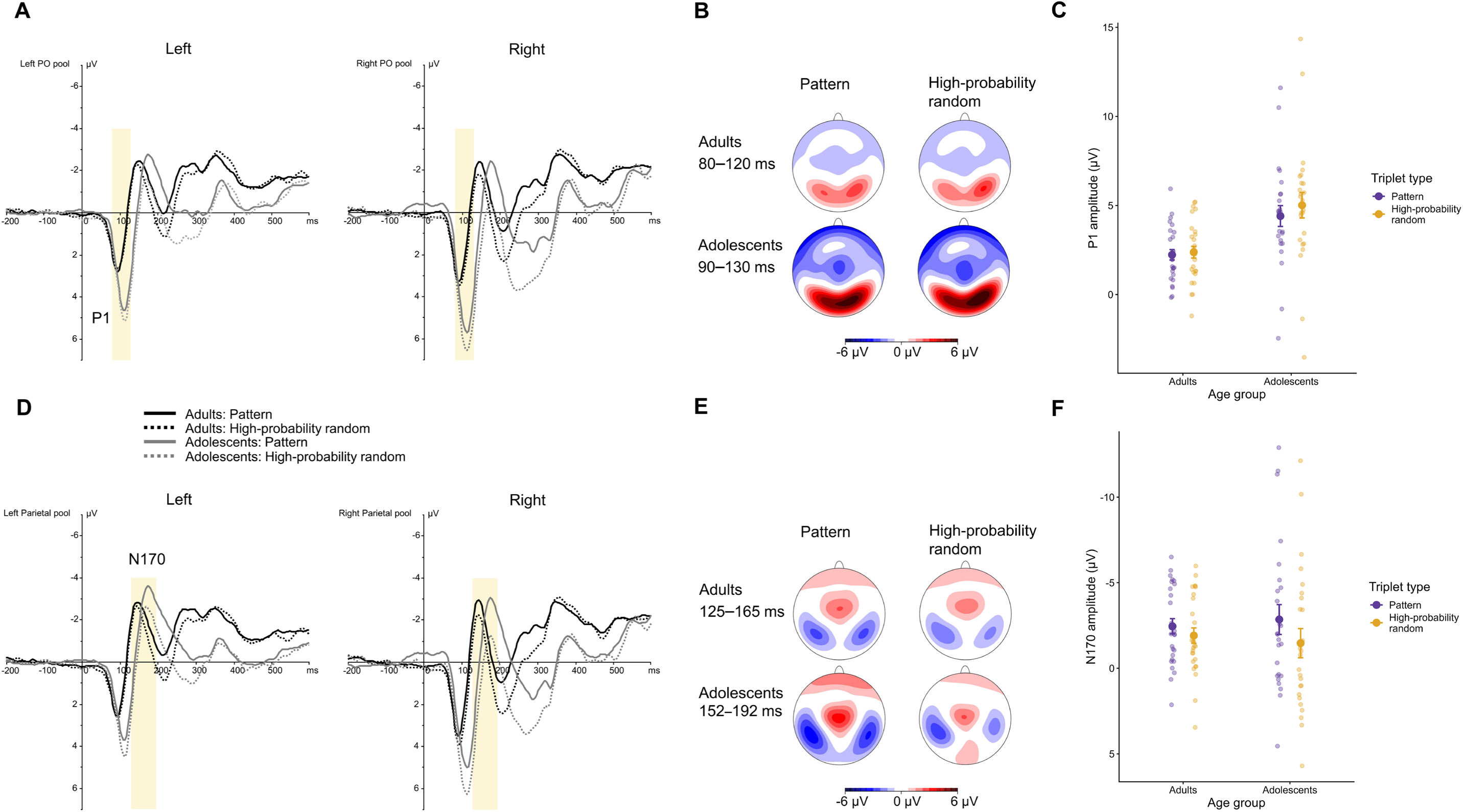
P1 and N170 results. **(A)** Grand average stimulus-locked ERP waveforms over the left and right parieto-occipital (PO) electrode pool (O1, O9, P7, P9 and O2, O10, P8, P10) are presented, displaying the P1 component for pattern and high-probability random triplets in the adult and adolescent groups, averaged for all block bins. The light yellow shaded area indicates the time window in which the P1 peak was quantified (80-120 ms for adults and 90-130 ms for adolescents). Zero ms indicates stimulus onset. **(B)** The scalp topography (amplitude distribution) of the P1 component is presented separately for adults and adolescents as well as for pattern and high-probability random triplets. **(C)** Mean P1 amplitudes are presented in each group for pattern and high-probability random triplets. Light-colored points represent individual participants’ values, whereas dark-colored circles represent mean group values. Error bars indicate the standard error of the mean. **(D)** Grand average stimulus-locked ERP waveforms over the left and right parietal electrode pool (P7, P9 and P8, P10) are presented, displaying the N170 component for pattern and high-probability random triplets in the adult and adolescent groups, averaged for all block bins. The light yellow shaded area indicates the time window in which the N170 peak was quantified (125-165 ms for adults and 152-192 ms for adolescents). Zero ms indicates stimulus onset. **(E)** The scalp topography (amplitude distribution) of the N170 component is presented separately for adults and adolescents as well as for pattern and high-probability random triplets. **(F)** Mean N170 amplitudes are presented in each group for pattern and high-probability random triplets. Light-colored points represent individual participants’ values, whereas dark-colored circles represent mean group values. Error bars indicate the standard error of the mean. Note that negativity is plotted upwards in all plots of grand average ERP waveforms as well as in panel F.

Finally, the Triplet type × Laterality interaction indicated that the triplet type difference varied over the electrode sides. Post-hoc analysis revealed that over the right electrodes, P1 amplitude was more positive for high-probability random trials than pattern trials (*M_pattern_* = 3.66 µV, *M_random_* = 4.23, *p* < .001), while there was no difference in amplitude over the left electrodes (*M_pattern_* = 2.97 µV, *M_random_* = 3.16 µV, *p* = .16, Fig. S1).

#### 3.2.2. N170 component

A mixed ANOVA with Age group (adults vs. adolescents) as a between-subjects factor and Triplet type (pattern vs. high-probability random trials), Block (Blocks 1-5, 6-10, 11-15 and 16-20), and Laterality (right vs. left) as within-subject factors was conducted on the mean amplitude of N170. The exact statistics are presented in Table 2.

**Table 2.** ANOVA results for N170 component.

| Main effects and interactions | *F* | *p* | *η<sup>2</sup><sub>p</sub>* |
|---|---|---|---|
| Age group | 0.001 | .98 | < .001 |
| Triplet type | 43.15 | **< .001** | .46 |
| Block | 1.54 | .22 | .03 |
| Laterality | 3.12 | *.08* | .06 |
| Age group × Triplet type | 8.19 | **.006** | .14 |
| Age group × Block | 10.49 | **< .001** | .17 |
| Age group × Laterality | 1.19 | .28 | .02 |
| Triplet type × Block | 3.28 | **.02** | .06 |
| Triplet type × Laterality | 15.30 | **< .001** | .23 |
| Block × Laterality | 1.39 | .25 | .03 |
| Age group × Triplet type × Block | 1.20 | .31 | .02 |
| Age Group × Triplet type × Laterality | 1.88 | .18 | .04 |
| Age group × Block × Laterality | 1.41 | .25 | .03 |
| Triplet type × Block × Laterality | 0.82 | .48 | .02 |
| Age group × Triplet type × Block × Laterality | 1.47 | .23 | .03 |

*Notes.* Significant (*p* < .05) results are presented in **bold** while tendencies (*p* < .10) are presented in *italics*.

The ANOVA revealed a more negative mean amplitude for pattern trials (*M* = −2.65 µV) than for high-probability random trials (*M* = −1.69 µV). A significant Age group × Triplet type interaction was also observed, suggesting a difference in amplitudes for triplet types between age groups. Both groups exhibited a more negative amplitude for pattern trials than high-probability random trials, and the difference was greater in adolescents (adults: *M_pattern_* = −2.45 µV, *M_random_* = −1.91 µV, *p* = .01; adolescents: *M_pattern_* = −2.85 µV, *M_random_* = −1.47 µV; *p* < .0001, see Fig. 3D, E and F).

A significant Age group × Block interaction was also observed, indicating that the temporal evolution of N170 amplitude differed between age groups (Fig. S2). In adults, N170 amplitudes became less negative across blocks, with significant changes from Blocks 1-5 to Blocks 11-15 and 16-20, as well as from Blocks 6-10 to 16-20 (all *p*s < .05). In contrast, adolescents showed a different pattern, with N170 amplitudes becoming more negative from Blocks 1-5 to Blocks 11-15 (*p* = .03), while no other block comparisons reached significance (all *p*s > .06).

A significant Triplet × Block interaction was also observed, reflecting changes in the differences between triplet types across blocks. Pattern trials elicited more negative N170 amplitudes than high-probability random trials in all blocks (all *ps* < .001). However, the magnitude of this difference decreased across blocks, from the largest difference in Blocks 1-5 (*M_pattern_* = −2.82 µV, *M_random_* = −1.55 µV, *p* < .001) to smaller differences in subsequent blocks (Blocks 6-10: *M_pattern_* = −2.70 µV, *M_random_* = −1.89 µV, *p* < .001; Blocks 11-15: *M_pattern_* = −2.68, µV; *M_random_* = −1.75 µV, *p* < .001; Blocks 16-20: *M_pattern_* = −2.41 µV, *M_random_* = −1.57 µV, *p* < .001).

Finally, the Triplet type × Laterality interaction indicated that the triplet type difference varied across electrode sites (Fig. S3). Post hoc comparisons showed that pattern trials elicited more negative N170 amplitudes than high-probability random trials over both left (*M_pattern_* = - 2.83 µV, *M_random_* = −2.20 µV, *p* < .001) and right electrodes (*M_pattern_* = −2.47 µV, *M_random_* = −1.18 µV, *p* < .001), with a larger difference over the right electrodes.

#### 3.2.3. P3 peak

A mixed ANOVA with Age group (adults vs. adolescents) as a between-subjects factor and Triplet type (pattern vs. high-probability random trials), Block (Blocks 1-5, 6-10, 11-15 and 16-20) and Pool (central vs. parietal pools) as within-subject factors was conducted on the mean amplitude of P3 peak. The exact statistics are presented in Table 3.

**Table 3.**
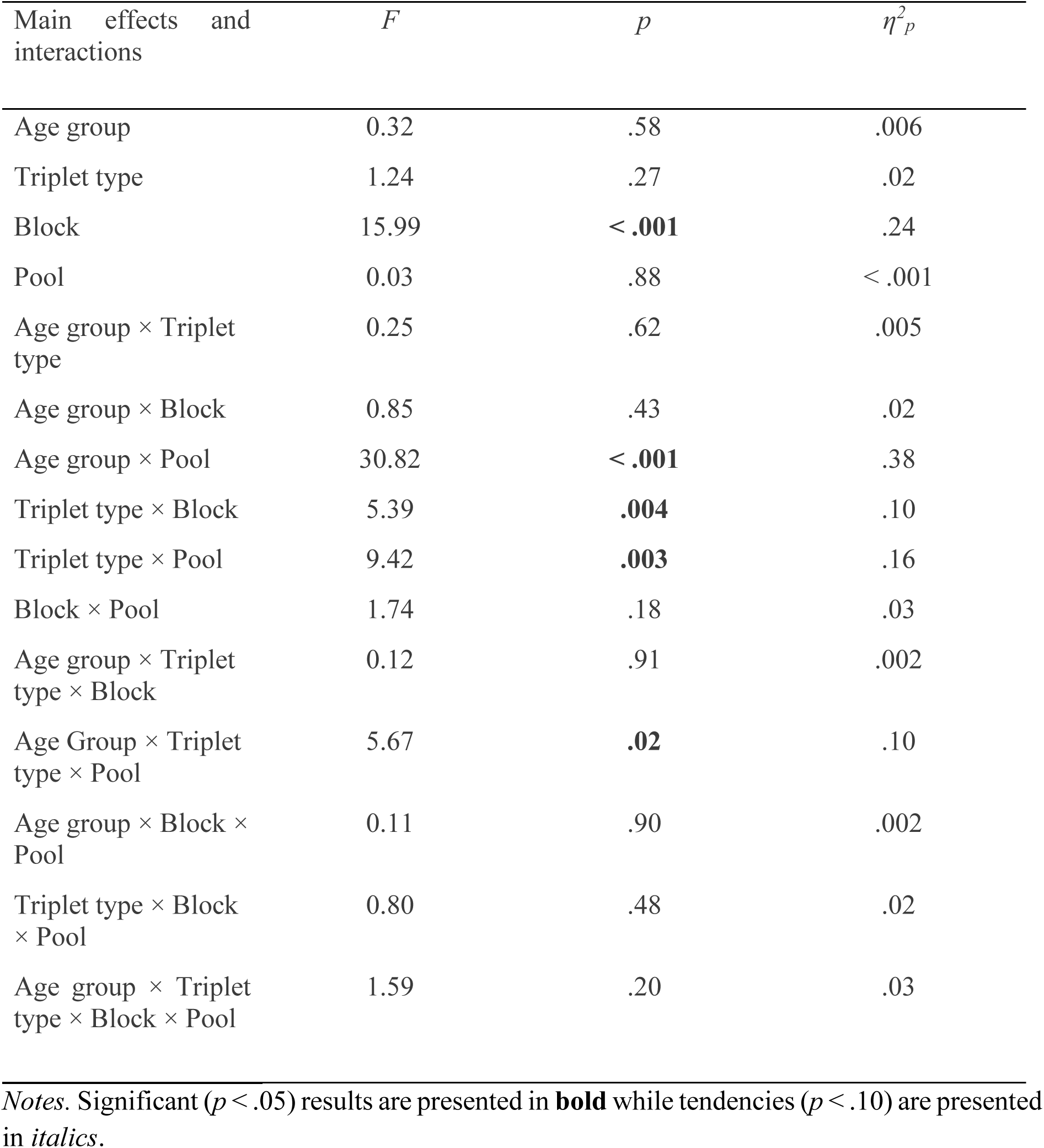
ANOVA results for P3 peak.

| Main effects and interactions | *F* | *p* | *η<sup>2</sup><sub>p</sub>* |
|---|---|---|---|
| Age group | 0.32 | .58 | .006 |
| Triplet type | 1.24 | .27 | .02 |
| Block | 15.99 | **< .001** | .24 |
| Pool | 0.03 | .88 | < .001 |
| Age group × Triplet type | 0.25 | .62 | .005 |
| Age group × Block | 0.85 | .43 | .02 |
| Age group × Pool | 30.82 | **< .001** | .38 |
| Triplet type × Block | 5.39 | **.004** | .10 |
| Triplet type × Pool | 9.42 | **.003** | .16 |
| Block × Pool | 1.74 | .18 | .03 |
| Age group × Triplet type × Block | 0.12 | .91 | .002 |
| Age Group × Triplet type × Pool | 5.67 | **.02** | .10 |
| Age group × Block × Pool | 0.11 | .90 | .002 |
| Triplet type × Block × Pool | 0.80 | .48 | .02 |
| Age group × Triplet type × Block × Pool | 1.59 | .20 | .03 |

*Notes.* Significant (*p* < .05) results are presented in **bold** while tendencies (*p* < .10) are presented in *italics*.

The analysis revealed a significant main effect of Block on P3 peak amplitude, with amplitudes decreasing across the task. P3 peak amplitude was highest in the first block (*M* = 3.59 µV) and progressively decreased across subsequent blocks. Follow-up comparisons showed that Blocks 1-5 differed significantly from all subsequent blocks (all *ps* ≤ .002), and Blocks 16-20 showed lower amplitudes compared with both Blocks 6-10 and 11-15 (both *ps* < .05), whereas Blocks 6-10 and 11-15 did not differ (*p* = .96).

A significant Triplet type × Block interaction was present, suggesting that the difference between triplet types changed across the task (Fig. S4). Post hoc analysis showed that in Blocks 1-5, pattern trials elicited higher P3 peak amplitude (*M* = 3.77 µV) than high-probability random trials (*M* = 3.42 µV, *p* = .003). However, this difference was no longer significant in the following blocks (all *ps* > .09), suggesting that the P3 peak amplitude difference between pattern and high-probability random trials was most pronounced at the beginning of the task and diminished over time.

A significant Age group × Pool interaction was also present, indicating a difference in P3 peak amplitude over the electrode pools between the age groups (Fig. 4A, B and C). Post hoc analysis showed that in adults, amplitude was higher over the central pool (*M* = 3.90 µV) compared to the parietal pool (*M* = 2.47 µV, *p* < .001). In adolescents, however, the pattern was reversed: amplitude was higher over the parietal pool (*M* = 4.23 µV) than over the central pool (*M* = 2.24 µV, *p* < .001).

**Figure 4.**
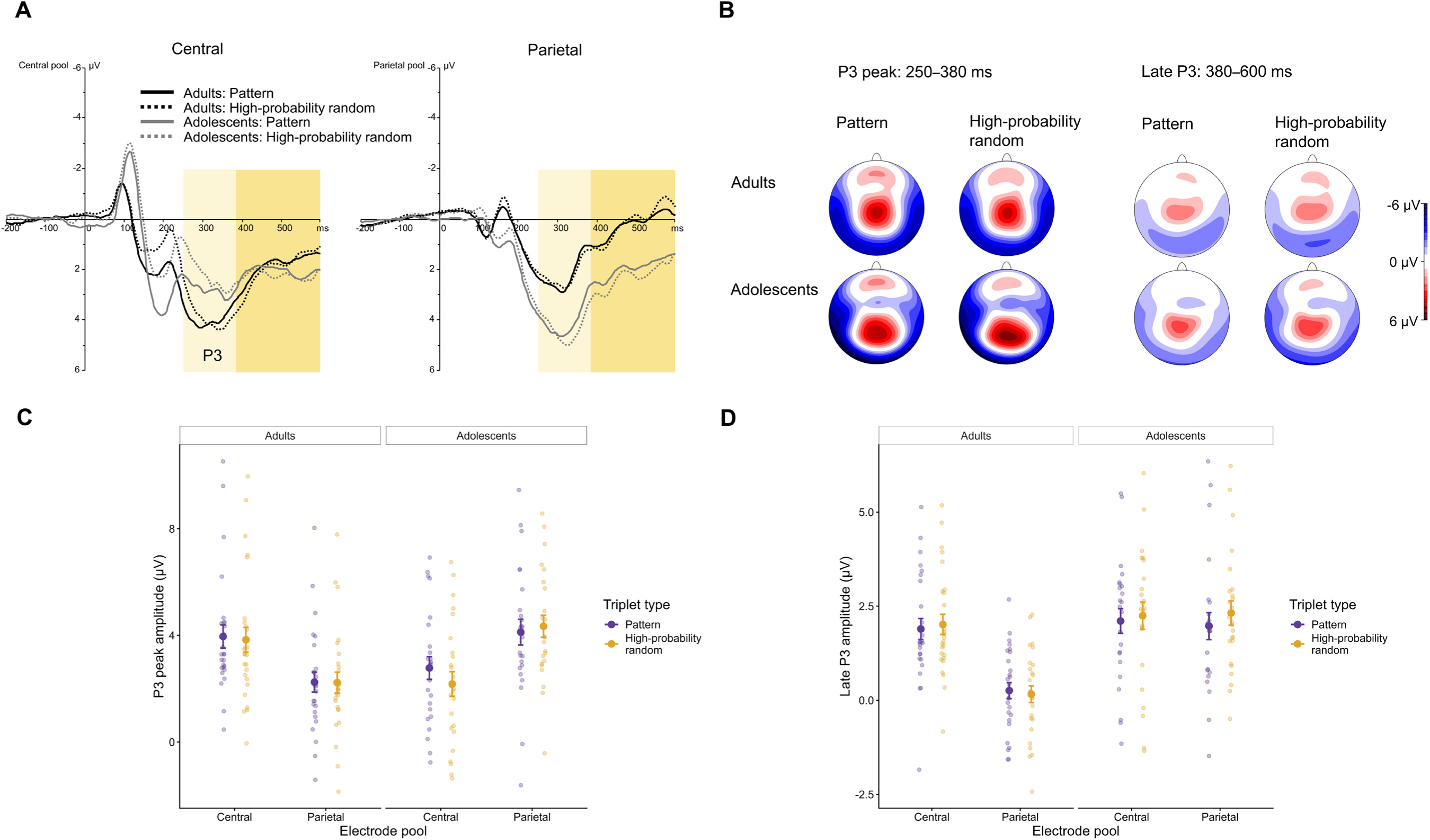
P3 results. **(A)** Grand average stimulus-locked ERP waveforms over the central (CP1, CP2, Cz, CPz) and parietal (Pz, P1, P2, PO1, PO2) electrode pools are presented, displaying the P3 component for pattern and high-probability random triplets in the adult and adolescent groups, averaged for all block bins. The P3 component was analyzed in two time windows: an earlier interval centered around the P3 peak marked by light yellow shading (250-380 ms) and a later interval capturing its descending portion marked by dark yellow shading (380-600 ms). Zero ms indicates stimulus onset. **(B)** The scalp topography (amplitude distribution) of the P3 peak and late P3 are presented separately for adults and adolescents as well as for pattern and high-probability random triplets. **(C)** Mean P3 peak amplitudes and **(D)** mean late P3 amplitudes are presented in each group for pattern and high-probability random triplets, separately over the central and parietal electrode pools. Light-colored points represent individual participants’ values, whereas dark-colored circles represent mean group values. Error bars indicate the standard error of the mean.

Moreover, a difference over the electrode pools also emerged concerning the triplet types (Triplet type × Pool interaction). Over the central pool, pattern trials elicited a higher P3 peak amplitude (*M* = 3.37 µV) than high-probability random trials (*M* = 3.00 µV, *p* = .03). In contrast, over the parietal pool, P3 peak amplitude did not differ between high-probability random (*M* = 3.28 µV) and pattern trials (*M* = 3.18 µV, *p* = .37).

Importantly, a significant Age group × Triplet type × Pool interaction was also observed, indicating that the effect of triplet type on P3 peak amplitude differed between age groups and electrode pools. Consistent with the two-way interactions, post hoc comparisons showed that, in adults, P3 peak amplitudes did not differ between pattern and high-probability random trials over either the central pool (*p* = .59) or the parietal pool (*p* = .90). In adolescents, pattern trials elicited higher P3 amplitude (*M* = 2.78 µV) than high-probability random trials (*M* = 2.17 µV) over the central pool (*p* = .01), whereas no significant difference was observed over the parietal pool (*p* = .17, Fig. 4C).

#### 3.2.4. Late P3

A mixed ANOVA with Age group (adults vs. adolescents) as a between-subjects factor and Triplet type (pattern vs. high-probability random trials), Block (Blocks 1-5, 6-10, 11-15 and 16-20) and Pool (central vs. parietal pools) as within-subject factors was conducted on the mean amplitude of late P3. The exact statistics are presented in Table 4.

**Table 4.** ANOVA results for late P3.

| Main effects and interactions | *F* | *p* | *η<sup>2</sup><sub>p</sub>* |
|---|---|---|---|
| Age group | 10.95 | **.002** | .18 |
| Triplet type | 3.68 | *.061* | .069 |
| Block | 18.50 | **< .001** | .27 |
| Pool | 12.72 | **.001** | .20 |
| Age group × Triplet type | 2.98 | *.091* | .06 |
| Age group × Block | 0.48 | .65 | .009 |
| Age group × Pool | 11.83 | **.001** | .19 |
| Triplet type × Block | 3.00 | **.045** | .06 |
| Triplet type × Pool | .002 | .96 | < .001 |
| Block × Pool | 0.87 | .42 | .02 |
| Age group × Triplet type × Block | 3.11 | **.04** | .06 |
| Age Group × Triplet type × Pool | 5.10 | **.03** | .09 |
| Age group × Block × Pool | 0.52 | .59 | .01 |
| Triplet type × Block × Pool | 0.22 | .83 | .004 |
| Age group × Triplet type × Block × Pool | 0.59 | .58 | .01 |

*Notes.* Significant (*p* < .05) results are presented in **bold** while tendencies (*p* < .10) are presented in *italics*.

The ANOVA showed a difference between adults and adolescents in the mean amplitude of late P3, with higher amplitude in adolescents (*M* = 2.16 µV) than adults (*M* = 1.08 µV). Mean amplitude was also higher over the central electrodes (*M* = 2.07 µV) compared to the parietal ones (*M* = 1.18 µV). Mean amplitude showed a gradual decrease across the task, with the largest amplitude observed in Blocks 1–5 (*M* = 1.99 µV). Post hoc comparisons revealed significantly lower amplitudes in all subsequent block bins compared with Blocks 1– 5 (all *ps* < .001). Amplitudes remained comparable between Blocks 6–10 and 11–15 (*p* = .55) before decreasing further in Blocks 16–20 relative to Blocks 11–15 (*p* = .049).

Crucially, the Age group × Triplet type × Pool interaction reached significance, showing that the effect of triplet type on late P3 amplitude differed between age groups and electrode pools (Fig. 4A, B and D). Follow-up comparisons revealed that in adults, late P3 amplitudes did not differ between pattern and high-probability random trials over either the central pool (*p* = .30) or the parietal pool (*p* = .39). On the contrary, in adolescents, a larger late P3 amplitude was observed for high-probability random trials compared to pattern trials over the parietal pool (*p* = .004), but not over the central pool (*p* = .25).

Furthermore, a significant Age group × Triplet type × Block interaction was also found, suggesting that the effect of triplet type on late P3 amplitude differed between age groups across the task (Fig. 5). For adults, no difference between the pattern and high-probability random trials could be observed in any block bins (all *p*s > .36). For adolescents, the difference in late P3 amplitude between pattern and high-probability random trials gradually increased as the task progressed. In Blocks 1-5, pattern and high-probability random trials did not differ significantly (*M_pattern_* = 2.65 µV, *M_random_* = 2.50 µV, *p* = .12). The difference approached significance in Blocks 6-10 (*M_pattern_* = 1.96 µV, *M_random_* = 2.28 µV, *p* = .05), and became significant in Blocks 11-15 (*M_pattern_* = 1.85 µV, *M_random_* = 2.24 µV, *p* = .01) and Blocks 16-20 (*M_pattern_* = 1.69 µV, *M_random_* = 2.11 µV, *p* = .005).

**Figure 5.**
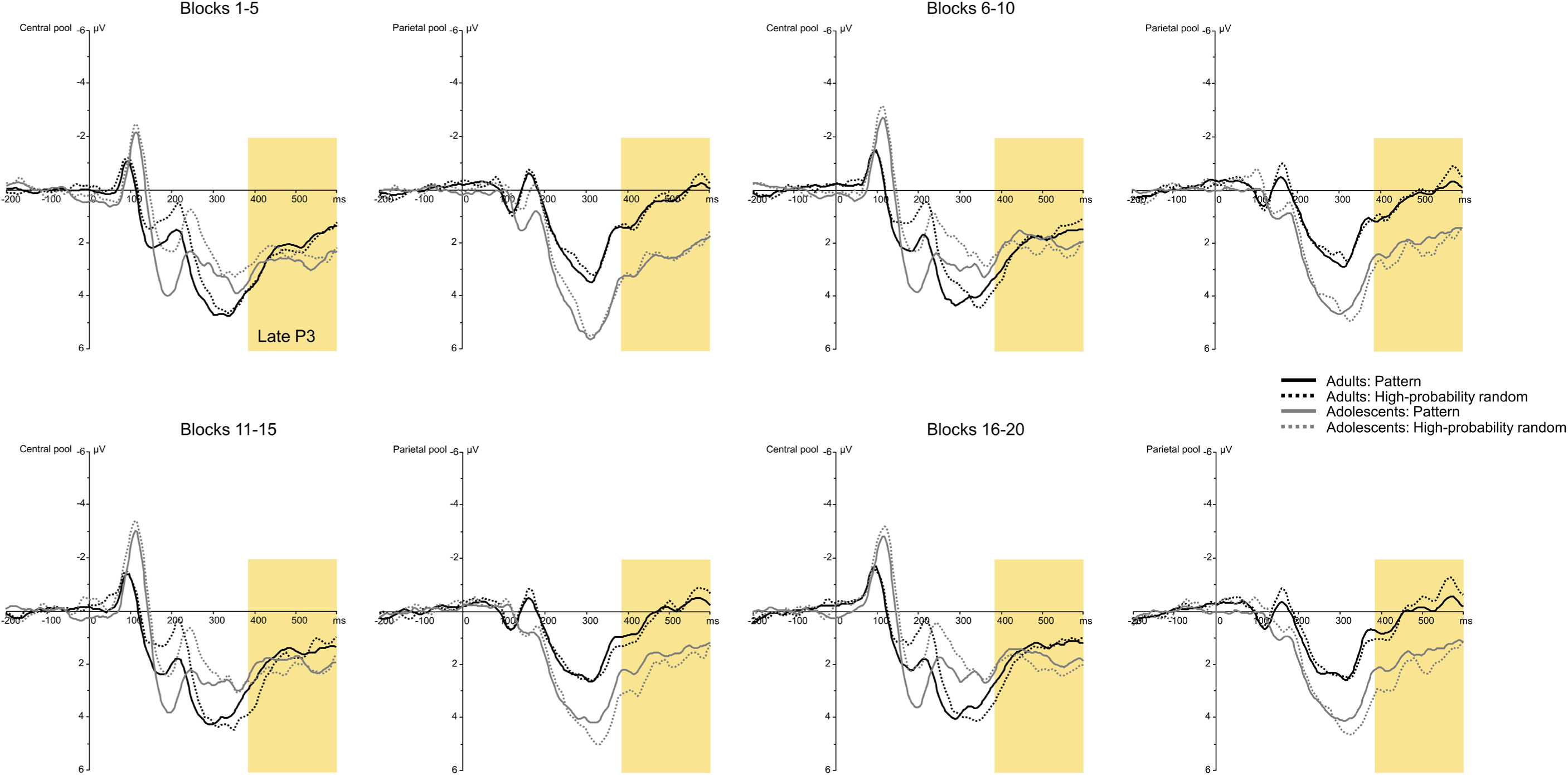
Late P3 results across the task. Grand average stimulus-locked ERP waveforms over the central (CP1, CP2, Cz, CPz) and parietal (Pz, P1, P2, PO1, PO2) electrode pool are presented, displaying the late P3 for pattern and high-probability random triplets in the adult and adolescent groups, separately for the four block bins. The dark yellow shaded area indicates the time window in which the late P3 was quantified (380-600 ms). Zero ms indicates stimulus onset.

**Figure 6.**
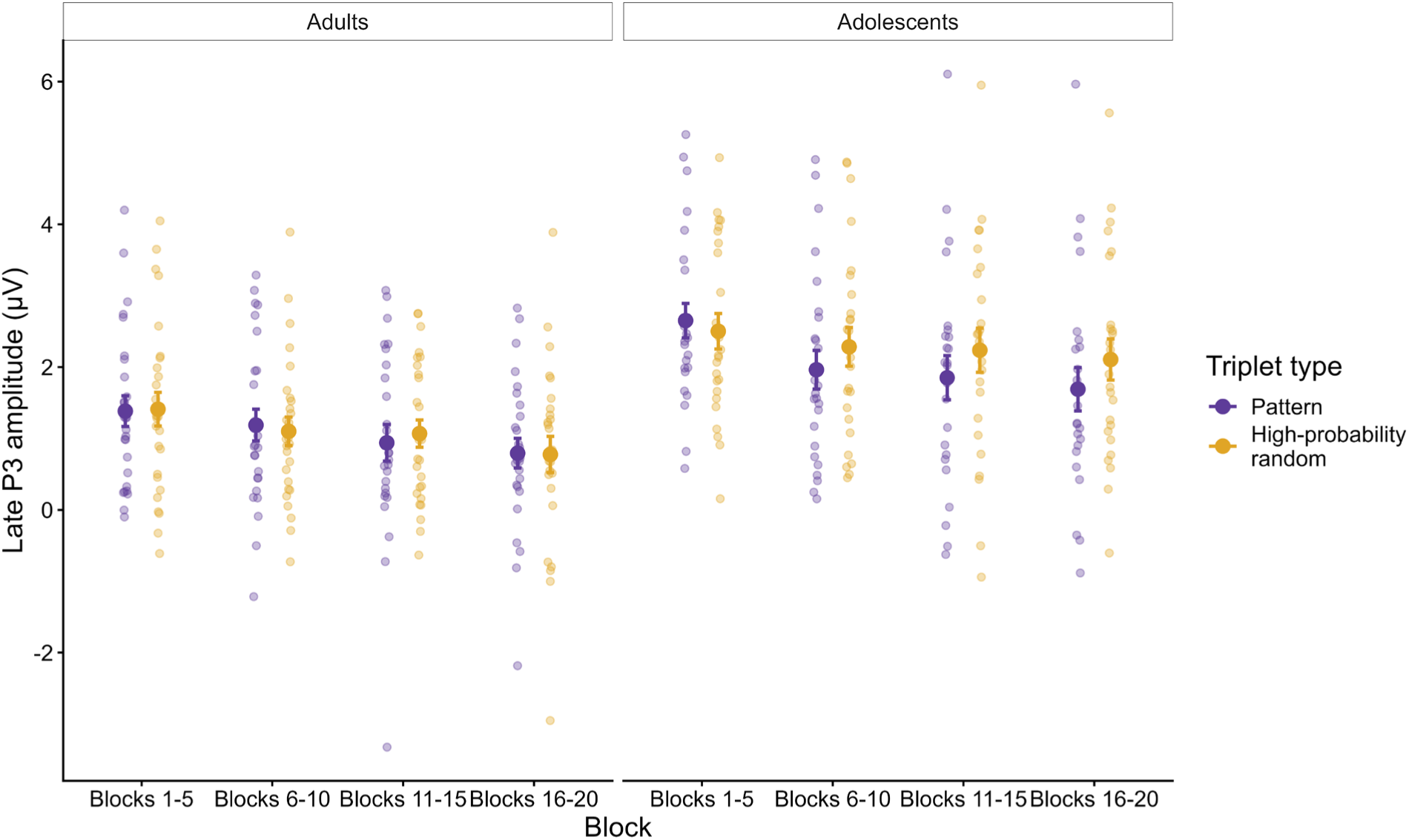
Mean late P3 amplitudes across the task. Mean late P3 amplitudes are presented in each group for pattern and high-probability random triplets separately for the four block bins, collapsed across the central and parietal electrode pools. Light-colored points represent individual participants’ values, whereas dark-colored circles represent mean group values. Error bars indicate the standard error of the mean.

#### 3.2.5. Summary of the age-related ERP findings

For conciseness, this section summarizes only the findings related to age differences in learning-related effects. Across ERP components, age group was associated with differences in the neural differentiation of pattern and high-probability random trials. Considering the early components, adolescents showed larger P1 amplitudes for high-probability random than pattern trials, while amplitudes for the two trial types were similar in adults. For N170, both groups showed more negative amplitudes for pattern than high-probability random trials, but this difference was substantially larger in adolescents.

Age-related differences were also evident at later processing stages. For the P3 peak, a significant Age group × Triplet type × Pool interaction indicated that adolescents showed higher P3 amplitudes for pattern than high-probability random trials over the central pool, whereas no triplet-related differences were observed in adults or over the parietal pool. For late P3, significant Age group × Triplet × Pool and Age group × Triplet × Block interactions indicated distinct patterns of triplet-related differentiation between the groups. Adults showed no significant pattern–random differences across electrode pools or block bins. In adolescents, however, high-probability random trials elicited higher late P3 amplitudes than pattern trials over the parietal pool, and this difference emerged progressively across the task, becoming significant from Blocks 11–15 onward. Overall, age-related differences in learning-related neural responses were evident across multiple stages of processing, with distinct patterns emerging for early and late ERP components.

## 4. Discussion

The present study investigated how PSL is temporally implemented in the brain during the developmental variation across adolescence and young adulthood. We used a PSL task in which pattern and random events were matched in objective triplet probability but differed in whether the current event belonged to a visually distinguished repeating sequence or was a probabilistically predictable random event. At the behavioral level, both adolescents and young adults showed robust PSL, and the magnitude and trajectory of learning were comparable between the two groups. Adolescents tended to respond more slowly and less accurately overall, but these baseline differences did not account for the absence of age-related differences in PSL. In contrast, the temporal distribution of PSL-related ERP effects differed markedly between groups. In adolescents, PSL-related differentiation extended from the early P1 through the N170 and P3 peak into the late P3 range, whereas in adults it was reliably expressed only at the N170 stage. Thus, although both groups acquired and behaviorally expressed the sequential regularities to a comparable degree, the corresponding neural differentiation was distributed across a broader processing interval in adolescents. These findings suggest that developmental change from adolescence to adulthood may concern not simply how much sequential information is learned, but when and for how long learned regularities influence ongoing information processing.

Developmental differences were already evident during the early stages of visual processing. Across participants, P1 amplitudes were larger over right than left posterior sites, and the PSL-related differentiation was likewise most pronounced over the right hemisphere. Overall P1 amplitude was substantially larger in adolescents than in adults, consistent with previous evidence for continuing developmental changes in early visual responses across adolescence (Itier & Taylor, 2004; Kuefner et al., 2010; Segalowitz et al., 2010). Importantly, adolescents showed a reliable P1 difference between pattern and high-probability random trials, with larger amplitudes for the latter, whereas no corresponding differentiation was observed in adults. The subsequent N170 showed a different developmental profile. Overall N170 amplitude was comparable between age groups, in line with previous developmental findings, but pattern trials elicited more negative amplitudes than high-probability random trials in both adolescents and adults. This PSL-related N170 differentiation was nevertheless substantially larger in adolescents and, similarly to the P1 effect, was more pronounced over right posterior sites. The two groups also differed in how N170 amplitude changed across the task: amplitudes became more negative with task progression in adolescents but less negative in adults, irrespective of trial type. Thus, early visual processing differed developmentally both in its overall response characteristics and in the extent to which pattern and high-probability random events were differentiated.

Although the P1 and N170 showed opposite amplitude effects, these differences should not necessarily be interpreted as reflecting two independent or functionally opposing processes. In adolescents, the pattern–random distinction was already present in the P1 range, where pattern trials elicited reduced positivity relative to high-probability random trials, and continued into the N170 range as a more negative response to pattern trials. Thus, at the level of the underlying waveform, the differentiation between the two trial types remained in the same overall negative direction across the successive P1 and N170 intervals. The two analyses were also not fully independent spatially or temporally: the P1 was quantified over a broader parieto-occipital pool and the N170 over a more restricted parietal pool, with partial overlap, while the corresponding time windows followed one another within a partly continuous waveform. This is relevant developmentally because N170 morphology can depend in part on preceding P1 activity, making it important to consider changes in the two components jointly rather than in isolation (Kuefner et al., 2010). Taken together, the adolescent P1 and N170 effects may therefore reflect an evolving and relatively sustained differentiation between pattern and high-probability random events across successive stages of early visual processing, rather than two discrete effects with opposite functional meanings. In adults, by contrast, this differentiation was not evident in the P1 range and emerged only during the N170, suggesting that the early neural distinction between the two event types extended over a broader temporal interval in adolescents.

Because pattern and high-probability random trials were both the final elements of high-probability triplets, the observed P1 and N170 differences cannot be explained by a simple difference in objective event probability. At the same time, the two trial types differed in other respects: they had different sequence status, were visually distinguished, and pattern events were explicitly task-relevant because participants were instructed to search for their repeating order. The early ERP effects are therefore unlikely to constitute process-pure indices of PSL and may instead reflect interactions among learned sequential structure, perceptual cueing, attention, and task-related processing. Predictive-processing accounts emphasize that neural responses are shaped not only by how probable an event is, but also by the relative weighting of prior expectations and incoming sensory information. Attention and precision (i.e., the estimated reliability of a signal) can influence this balance by modulating the gain assigned to sensory input or prediction-error signals (De Lange et al., 2018; Summerfield & De Lange, 2014). From this perspective, the larger P1 to high-probability random trials may reflect greater reliance on incoming sensory information during early visual processing, because the current event was not determined by the repeating sequence even though it occurred in a high-probability context. The larger N170 to pattern trials may then reflect a later stage at which sequence-defined status and task relevance contribute more strongly to the differentiation between event types. These interpretations remain tentative, however, because the present task did not independently manipulate probability, sequence status, visual cueing, attention, or precision.

The present P1 findings are broadly consistent with previous evidence that early visual processing can be modulated by acquired sequential regularities, although the direction and even the presence of such effects appear to depend strongly on task context. In an SRT paradigm, Lum et al. (2019) reported a reduction in P1 amplitude with sequence learning, whereas P1 amplitude in the present study increased across task blocks irrespective of trial type. This difference suggests that P1 modulation does not have a fixed directional signature of sequence learning and may instead depend on the specific structure of the task, attentional demands, and the stage of learning. Consistent with this variability, Fujii et al. (2022) did not observe reliable P1 modulation despite clear behavioral sequence learning. A similar lack of directional consistency is evident in studies of learned orthographic regularities. In children, Tong et al. (2023) found larger P1 amplitudes for highly consistent forms but larger N170 amplitudes for lower-consistency forms. In adults, N170 attenuation has been reported for highly consistent regularities in one study (Tong et al., 2020b), whereas another found the opposite pattern, with larger N170 responses for more consistent associations (Tong et al., 2020a). This variability suggests that N170 amplitude does not have a fixed relationship with acquired regularity, but may reflect different combinations of adaptation, processing efficiency, familiarity, and sensitivity to learned structure depending on task demands. Together, these findings caution against assigning a single functional meaning to the larger N170 for pattern trials observed here. Rather, the present P1–N170 pattern may reflect a shift from stronger reliance on incoming sensory information at the P1 stage toward a later differentiation that is more strongly shaped by sequence-defined status and task relevance.

Taken together, the early ERP results point to stronger overall engagement of visual processing in adolescents, together with a stronger and temporally more extended differentiation of pattern and high-probability random events. This developmental pattern is consistent with evidence that early visual ERP morphology, as well as broader structural and functional brain organization, continues to change across adolescence (Segalowitz et al., 2010). At the same time, these differences should not be understood simply as markers of neural immaturity. The cued ASRT task requires learned sequential regularities to be coordinated with deliberate attention to sequence-relevant events and with goal-directed processing, functions that themselves continue to develop during adolescence (Forest et al., 2023; Thillay et al., 2015). Thus, the stronger and more prolonged early differentiation observed in adolescents may reflect developmental differences in how learned regularities are integrated with perceptual and attentional processing, even when the amount of behavioral learning is comparable across age groups.

Developmental differences were also evident in the broader P3 response, particularly in its spatial distribution. The P3 peak showed a more central maximum in adults but a broader and more posterior distribution in adolescents: amplitude was larger over the central than parietal pool in adults, whereas the opposite pattern was observed in adolescents. This topographic difference is broadly consistent with previous evidence that P3 morphology and scalp distribution continue to change across adolescence and young adulthood (Mathes et al., 2016; Segalowitz et al., 2010; Thillay et al., 2015; van Dinteren et al., 2014b). In contrast, developmental differences in the timing of the P3 response were less prominent, which is consistent with the relatively modest age-related differences in behavioral response speed observed here.

Across the whole sample, the differentiation between pattern and high-probability random trials at the P3 peak was strongest during the first five blocks and was no longer reliable later in the task. P3 peak amplitude decreased across task progression, with a descriptively stronger reduction for pattern trials, thereby diminishing the difference between the two trial types over time (Fig. S4). This temporal profile resembles previous findings in which P3 modulation was most pronounced during the first half of learning in the cued ASRT task (Kóbor et al., 2018). P3 amplitude has commonly been linked to the allocation of attentional and processing resources to task-relevant information (Polich, 2007; Polich & Criado, 2006), and statistical learning studies likewise suggest that increasing predictability can reduce P3 amplitude as processing becomes facilitated and requires fewer resources (Batterink, Reber, Neville, et al., 2015; Batterink, Reber, & Paller, 2015). In the present task, the initially larger P3 peak for pattern trials may therefore reflect greater task-related processing of explicitly cued sequence elements early in learning, with this demand diminishing as their sequence status became increasingly established.

A related interpretation comes from the context closure hypothesis of the P3. Pattern events completed expected sequential configurations and, particularly early in the task, may therefore have provided stronger closure of the currently represented sequence context (Daltrozzo et al., 2017; Jost et al., 2015; Verleger, 1988). Conversely, the smaller P3 peak for high-probability random trials may partly reflect greater processing or decision uncertainty, consistent with the slower and less accurate responses observed for these events (Beauducel et al., 2006; Johnson Jr, 1986; Kok, 2001). These interpretations are not mutually exclusive; rather, the initial difference in the P3 peak may reflect several partly overlapping task-related factors, including attentional allocation, task relevance, and decision demands, suggesting that the P3 peak indexes changing processing demands associated with the learned sequence rather than serving as a process-pure marker of PSL.

Importantly, however, the P3-peak effect was developmentally and spatially restricted. The Age group × Triplet × Pool interaction showed that reliable differentiation between pattern and high-probability random trials was present only in adolescents and only over the central electrode pool; adults showed no corresponding difference over either central or parietal sites. Thus, despite the across-sample Triplet × Block effect, evidence for PSL at the P3 peak was limited. This central adolescent effect should also be interpreted cautiously because the broader P3 response was more posterior in adolescents, and the descriptive pattern over parietal sites differed from that observed centrally (Fig. 4). In addition, visual inspection suggested a broad mid-latency posterior positivity, with a corresponding frontal negativity, extending approximately from 200 to 300 ms and overlapping substantially with the conventional P3-peak interval, particularly in adolescents. Similar mid-latency positivities have been described in previous studies examining visual perceptual processing (Bankó et al., 2011; Kovács et al., 2013) and orthographic regularity learning (Tong et al., 2020a). Because this activity was not formally quantified here, its contribution cannot be separated from the measured P3 peak. The adolescent P3 peak may therefore represent a relatively transitional stage between earlier perceptual differentiation and later evaluative processing rather than a clearly isolated learning-related component.

The late P3 showed an even clearer developmental differentiation. Overall late P3 amplitude was larger in adolescents than in adults, consistent with continuing developmental changes in later P3 activity across adolescence and young adulthood (cf. van Dinteren et al., 2014a). Its spatial distribution also differed between groups, although less markedly than for the P3 peak. More importantly, PSL-related differentiation in the late P3 was observed only in adolescents. High-probability random trials elicited larger amplitudes than pattern trials over parietal sites, and this difference emerged progressively across the task: it was absent during the first five blocks, approached significance in the second block bin, and became reliable during the second half of the task. Adults, by contrast, showed no reliable late-P3 differentiation between the two trial types at any electrode pool or phase of the task. Thus, whereas the P3-peak effect was relatively early, transient, and spatially restricted, the late-P3 effect provided stronger evidence that PSL continued to influence later evaluative processing in adolescents. Alternatively, the late P3 separation in adolescents could, at least partly, reflect age-related differences in sustained attention, arousal, or fatigue over the long task, not only learning-related updating.

Taken together, the P3 peak and late P3 showed different temporal profiles, suggesting that successive phases of the broader P3 response captured different aspects of the sequence learning context. The P3-peak differentiation was strongest near the beginning of the task and diminished with practice, whereas the late-P3 differentiation emerged gradually and became reliable only later in learning. This dissociation argues against treating the broader P3 as a unitary component which is sensitive to learning effects (cf. Kóbor et al., 2019; Takacs et al., 2024; Takács et al., 2021). Instead, the increasing late-P3 response to high-probability random trials may indicate that these events continued to require greater evaluation or updating once the repeating sequence had become established. Importantly, this late differentiation emerged between trial types that were matched in objective triplet probability, indicating that it reflected differences beyond event probability alone. At the same time, the two trial categories differed in their overall frequency: pattern trials constituted 50% of the task, whereas high-probability random trials constituted 12.5%. Thus, although both belonged to high-probability triplets, the random high-probability events were less frequent as a trial category and may therefore have carried greater contextual novelty, lower base-rate expectancy, or weaker and more variable stimulus–response associations.

One possible interpretation of the late-P3 effect is provided by the context updating account, according to which P3 activity reflects processes involved in revising the current representation of the environment when incoming information requires updating (Donchin, 1981; Donchin & Coles, 1988). High-probability random events may have required greater updating than pattern events because, although they occurred within a highly probable sequential context, their current identity was not fixed by the repeating sequence. Once the pattern sequence had become well established, these random events may therefore have carried more information requiring evaluation against the current sequential model. The fact that the late-P3 difference increased rather than decreased across task progression is compatible with this interpretation. A related possibility is that high-probability random events required stronger reactivation or reconfiguration of stimulus–response associations because their current response was not determined by the repeating sequence, potentially contributing to their larger late P3 (cf. Verleger, 2020; Verleger et al., 2015, 2017). These interpretations remain tentative, however, because P3 amplitude cannot uniquely identify context updating or stimulus–response reconfiguration, and the present task did not directly measure changes in internal representations. Moreover, age-related differences in sustained attention, arousal, or fatigue over the course of the relatively long task may have contributed to the different temporal profiles of P3 differentiation observed in adolescents and adults.

The present findings only partly overlap with our earlier adult ERP studies using the ASRT task, which differed in task length, cueing, and ERP quantification (Kóbor et al., 2018, 2019). Some broad similarities are nevertheless apparent, particularly the sensitivity of early ERP components and P3-range activity to sequence-related distinctions. Moreover, P3-related effects changed over the course of the task in both the earlier and present studies, although the exact pattern differed across experiments. Notably, although the N170 was not quantified separately in the earlier cued study, the published waveforms appear broadly compatible with the present pattern of more negative responses to pattern than high-probability random events (Kóbor et al., 2018). At the same time, direct comparison across studies remains limited by differences in task structure and analysis choices, especially between cued and uncued ASRT task versions. These differences may contribute to the component-specific discrepancies across studies and caution against treating any single ERP signature as a fixed neural marker of PSL.

## 5. Conclusions and future directions

The present findings identify a form of age-related difference that was not evident in behavior alone. Adolescents and young adults acquired sequential regularities to a comparable degree, yet the neural expression of this learning differed in its timing, spatial distribution, and persistence across processing stages. Adolescents showed stronger early visual engagement together with a more prolonged differentiation of pattern and high-probability random events that extended into later evaluative processing, whereas adults showed a more temporally circumscribed neural signature. This pattern of results does not imply a developmental advantage or disadvantage in PSL, but rather a reorganization of how learned sequential information is implemented across the processing stream. More broadly, the findings raise the possibility that apparently stable cognitive performance across adolescence and young adulthood may conceal continuing changes in the neural organization that supports it.

Future work should extend this approach to a broader developmental range, particularly by including children younger than the present adolescent sample, to determine when the broader temporal distribution of PSL-related neural effects first emerges and how it changes toward adulthood. Cross-sectional studies spanning childhood, adolescence, and young adulthood could provide an initial developmental map, whereas longitudinal designs would be especially informative for tracking within-person changes in the neural expression of PSL. In addition, modified task designs that selectively vary sequence status, event probability, visual cueing, or task relevance would help clarify which features of the cued ASRT task contribute most strongly to the age-related ERP differences observed across the P1, N170, and P3 ranges.

## Generative AI and AI-assisted technologies in the writing process

During the preparation of this manuscript, the authors used the AI-based tool ChatGPT (OpenAI) for language editing and stylistic refinement of the English text. The tool was not used for data analysis, statistical testing, or the generation of scientific conclusions. All outputs were critically reviewed, revised, and verified by the authors, who take full responsibility for the content of the publication.

## Data availability

The codes for analyzing preprocessed behavioral and EEG data are available via https://doi.org/10.5281/zenodo.25281863. EEG data in various formats (raw, pre-processed, segmented, etc.) will be provided upon request. The study has not been pre-registered.

## Author Contributions

**Eszter Tóth-Fáber:** Data curation, Formal analysis, Investigation, Project administration, Visualization, Writing – original draft, Writing – review and editing. **Andrea Kóbor:** Data curation, Formal analysis, Visualization, Writing – original draft, Writing – review and editing. **Ádám Takács:** Conceptualization, Data curation, Funding acquisition, Investigation, Methodology, Project administration, Supervision. **Lina Schubert:** Data curation, Investigation, Project administration. **Foroogh Ghorbani:** Investigation, Project administration. **Dezső Németh:** Resources, Supervision, Writing – review and editing. **Alexander Münchau:** Funding acquisition, Resources, Supervision, Writing – review and editing. **Christian Beste:** Conceptualization, Funding acquisition, Resources, Supervision, Writing – review and editing.

