## Supplementary Materials for "Probabilistic sequence learning is expressed differently across neurocognitive processing stages in adolescents and adults"

**Supplementary Table S1.** Results of the behavioral data analyses on ratio scores.

| Main effects and interactions | *F* | *p* | *η^2^_p_* |
| --- | --- | --- | --- |
| Accuracy data | | | |
| Age group | 2.75 | .10 | .05 |
| Block | 3.22 | 0.40 | .06 |
| Triplet type | 21.08 | **< .001** | .30 |
| Triplet type × Block | 1.62 | 0.19 | .03 |
| Age group × Block | 0.93 | .41 | .02 |
| Age group × Triplet type | 0.21 | .65 | .004 |
| Age group × Triplet type × Block | 0.26 | .85 | .005 |
| RT data | | | |
| Age group | 0.07 | .79 | .001 |
| Block | 46.43 | **< .001** | .48 |
| Triplet type | 49.00 | **< .001** | .50 |
| Triplet type × Block | 18.94 | **< .001** | .28 |
| Age group × Block | 0.70 | .50 | .01 |
| Age group × Triplet type | 0.03 | .86 | .001 |
| Age group × Triplet type × Block | 0.22 | .78 | .004 |

*Notes.* Significant results are presented in **bold**. On accuracy data, the significant main effect of Triplet type showed that participants were more accurate on pattern trials (*M* = 1.019) than on high-probability random trials (*M* = 0.999). On RT data, the significant main effect of Triplet type showed that participants were faster on pattern trials (*M* = 0.83) than on high-probability random trials (*M* = 1.01). The significant main effect of Block showed that participants became faster as the task progressed. The significant Block × Probability interaction suggests that PSL changed as the task progressed: post-hoc analyses revealed that learning was significant in all block bins and it increased over the task.

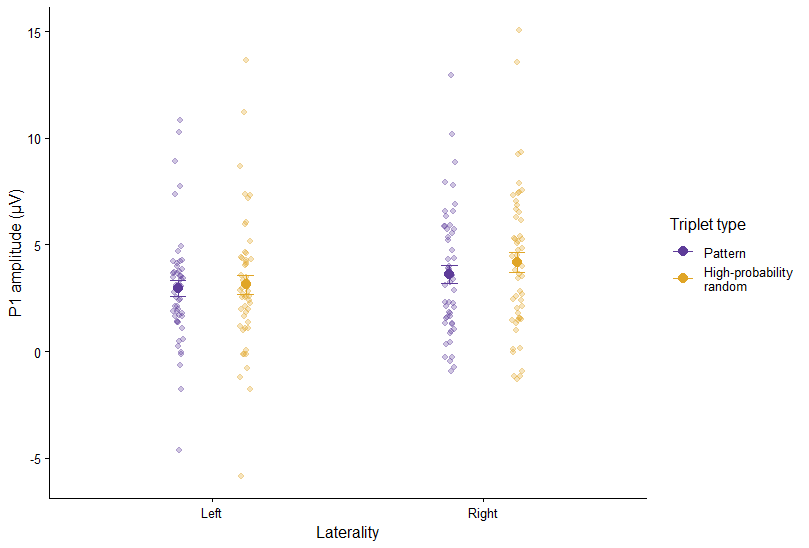

**Figure S1.** Mean P1 amplitudes are presented for pattern and high-probability random triplets, separately for the left and right electrode pools. Light-colored points represent individual participants’ values, whereas dark-colored circles represent mean values. Error bars indicate the standard error of the mean.

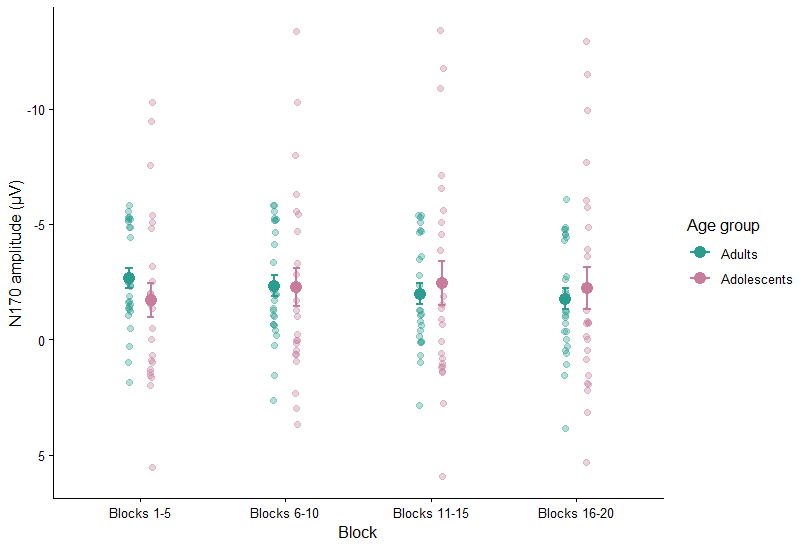

**Figure S2.** Mean N170 amplitudes are presented in each group collapsed across pattern and high-probability random triplets across the task. Note that negativity is plotted upwards here. Light-colored points represent individual participants’ values, whereas dark-colored circles represent mean group values. Error bars indicate the standard error of the mean.

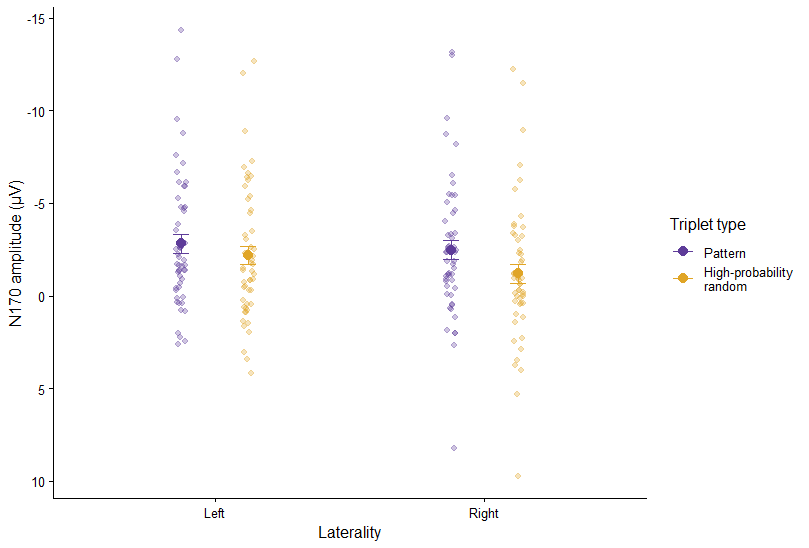

**Figure S3.** Mean N170 amplitudes are presented for pattern and high-probability random triplets, separately for the left and right electrode pools. Note that negativity is plotted upwards here. Light-colored points represent individual participants’ values, whereas dark-colored circles represent mean values. Error bars indicate the standard error of the mean.

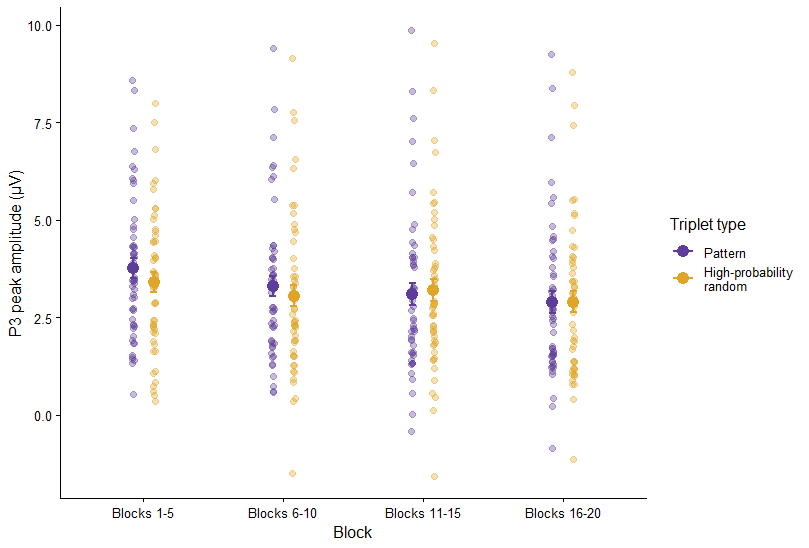

**Figure S4.** Mean P3 peak amplitudes are presented for pattern and high-probability random triplets across the task. Light-colored points represent individual participants’ values, whereas dark-colored circles represent mean values. Error bars indicate the standard error of the mean.
